# Automated and manual morphometry of routine Masson’s trichrome sections to characterise right atrial remodelling in a sex- and age-restricted cohort with and without AF

**DOI:** 10.64898/2026.12.13.773644

**Authors:** Zayna Nabeeha Alam, Nicola Tidbury, Sunil Jit Logantha Ramamoorthy Jeewanlal, Alfonso Bueno-Orovio, Gemma Charlesworth, Jiqiu Hou, Bilal H. Kirmani, Ulrich Schotten, Sander Verheule, Gary R. Mirams, Steven Lane, Gregory Y. H. Lip, Rebecca A. B. Burton

## Abstract

Atrial fibrillation (AF) is associated with structural remodelling of the atrial myocardium, yet the microscopic changes underlying different AF subtypes remain incompletely understood, and comparisons between groups can be confounded by sex and age. This study evaluated a workflow combining automated and manual morphometry of routine Masson’s trichrome sections to characterise connective tissue content and cardiomyocyte morphology in human right atrial tissue from male patients aged ≥64 years with sinus rhythm control (N=8) and atrial fibrillation (N=8, paroxysmal AF (pAF, N=3), and persistent AF (persAF, N=5)). Masson’s trichrome-stained sections were analysed using automated MATLAB-based tissue segmentation and manual histological measurements. Manual measurements were made by a trained technician blinded to group allocation, after a blinded trainer had correlated measurements from a small sample with those of the technician before the full dataset was segmented. Relative connective tissue content (RelCT) was quantified from whole-slide images, while cardiomyocyte cross-sectional area, nucleus-to-nucleus distance, and boundary-boundary distance between adjacent myocytes were measured in representative regions. RelCT did not differ between controls and AF as a group, or between controls and persAF; RelCT showed a non-significant trend towards being higher in pAF than in controls (adjusted p = 0.056; N=3), which is considered exploratory. Mixed-effects modelling demonstrated significantly greater cardiomyocyte area and nucleus-to-nucleus distance in persAF relative to controls, whereas pAF showed only a non-significant trend towards increased cell area. Boundary-boundary distance did not differ significantly between groups. In an exploratory direct comparison, cell area, nucleus-to-nucleus distance and boundary-boundary distance did not differ significantly between persAF and pAF. Descriptively, mean cardiomyocyte area was approximately 42% greater in pAF and 79% greater in persAF than in controls, and nucleus-to-nucleus distance was greatest in persAF. These findings suggest that, in this sex- and age-restricted cohort (all male, aged ≥64 years), cardiomyocyte cross-sectional area and nucleus-to-nucleus distance were greater in persistent AF than in controls, consistent with hypertrophy; persistent and paroxysmal AF did not differ significantly, and observations in pAF (N=3) are exploratory and warrant confirmation in larger cohorts.

**NEW AND NOTEWORTHY:** A key advantage is that structural features at the cellular scale, not only whole-slide tissue composition, can be quantified from a standard, widely available histological stain using conventional light microscopy, including on archived sections. This study describes a workflow combining automated whole-slide connective tissue quantification with trained, blinded manual morphometry of routine Masson’s trichrome sections of human right atrial tissue. In a sex- and age-restricted cohort (all male, aged ≥64 years), cardiomyocyte hypertrophy (reflected in increased cell area and nucleus-to-nucleus distance) was a feature of persistent AF relative to sinus rhythm control, whereas boundary-boundary distance did not differ between groups. Relative connective tissue content did not differ between control and AF as a group, and the numerically higher value in paroxysmal AF (N=3; adjusted p = 0.056) is exploratory. These findings support the use of routine histology for quantitative atrial morphometry and motivate larger cohorts to examine differences between AF subtypes.

## INTRODUCTION

Atrial fibrillation (AF) has a lifetime risk of approximately 1 in 3 to 1 in 5 individuals after the age of 45 years, making it a major and growing healthcare challenge; consequently, early recognition and appropriate treatment are important for reducing the risk of AF-related complications (Linz, Gawalko et al. 2024). AF is associated with a range of electrical and structural changes within the atria that contribute to disease initiation and persistence, although the precise mechanisms remain incompletely understood. Progressive remodelling of the atrial myocardium can create a self-perpetuating substrate in which AF promotes further electrical and structural changes, increasing the likelihood of arrhythmia maintenance (Wijffels, Kirchhof et al. 1995, Goette, Kalman et al. 2016, Vinciguerra, Dobrev et al. 2024). Indeed, structural remodelling contributes to the development of an electro-pathological substrate characterised by increasing conduction heterogeneity, electrical dissociation, and complex activation patterns during persistent AF (Allessie, de Groot et al. 2010), and conduction changes have been directly related to structural alterations (Verheule, Tuyls et al. 2010, Verheule, Tuyls et al. 2013). These remodelling processes may arise both because of AF itself and from underlying cardiac disease. Among the structural changes implicated in AF progression, fibrosis has received particular attention, with both histological and imaging studies suggesting that atrial fibrosis increases as AF advances (Frangogiannis 2021, Horrach, Bevis et al. 2026), although total fibrosis did not differ significantly between AF groups in some histological studies (Maesen, Verheule et al. 2022). Increasing evidence suggests that fibrosis is not merely a consequence of AF but may represent a distinct atrial cardiomyopathic process that contributes to the development and maintenance of the arrhythmogenic substrate (Kottkamp 2013, Goette, Corradi et al. 2024). Given the importance of myocardial microarchitecture in cardiac function, histological assessment of Masson’s Trichrome-stained sections provides a powerful means of quantifying cardiomyocyte morphology and connective tissue organisation, allowing structural remodelling to be examined at a scale not accessible by most clinical imaging modalities (Burton, Plank et al. 2006, Burton, Lee et al. 2014). Fibrosis is frequently considered a major structural contributor to AF progression (Karakasis, Theofilis et al. 2024); however, increasing evidence suggests that the spatial organisation of fibrotic tissue may be more important than the total amount present (Verheule, Tuyls et al. 2013, Ravelli, Masè et al. 2023). Endomysial fibrosis, which increases separation between adjacent cardiomyocytes (Verheule and Schotten 2021), has been associated with impaired electrical coupling and greater complexity of atrial conduction, highlighting the importance of examining tissue architecture at the microscopic level (Verheule, Tuyls et al. 2013, Maesen, Verheule et al. 2022). Despite increasing recognition of the importance of myocardial microarchitecture in AF, the microscopic structural differences between paroxysmal (pAF) and persistent AF (persAF) remain incompletely characterised. To limit confounding by sex, age, and smoking status, we studied a restricted cohort, and we considered approaches that can be applied to routinely processed Masson’s trichrome sections, which are broadly accessible. Recent work in mixed-sex surgical cohorts has linked endomysial fibrosis, rather than total connective tissue content, and cardiomyocyte hypertrophy to AF and atrial cardiomyopathy, using haematoxylin and eosin, Sirius red or fluorescent wheat germ agglutinin (WGA)-based quantification (Maesen, Verheule et al. 2022, Winters, Isaacs et al. 2023, Winters, Kawczynski et al. 2026). Whether cellular-scale information of this kind can be obtained from routine Masson’s trichrome sections, and what a sex- and age-restricted design adds, is less clear. Therefore, this study aimed to (i) describe a workflow combining automated whole-slide connective tissue quantification with trained, blinded manual morphometry of Masson’s trichrome-stained right atrial sections, and (ii) apply it to a sex- and age-restricted cohort of men with and without AF to examine connective tissue content, cardiomyocyte morphology, and cellular spacing, with pAF and persAF compared on an exploratory basis.

## MATERIALS AND METHODS

### Ethics

This research was undertaken as part of a larger-scale study; Insights into the underlying pathophysiology of atrial fibrillation: The ‘AF Big Picture’ Project (REC 21/EE/0040, IRAS ID: 265408).

This study follows inclusion and ethics in global research and was conducted following the Declaration of Helsinki. The use of any personal patient data was anonymised and securely stored in accordance with GDPR. Written informed consent was obtained from all participants before tissue collection. All human tissue was handled according to the Human Tissue Act 2004.

### Tissue collection and patient selection

Inclusion & Ethics: All patients gave written, informed consent before being enrolled. Human right atrial tissue samples were collected from patients at Liverpool Heart and Chest Hospital NHS Foundation Trust (LHCH). Participants were recruited to the study if they were undergoing cardiac surgery (Coronary Artery Bypass Grafting and/or Aortic/Mitral Valve repair or replacement), gave informed written consent and none of the exclusion criteria were met. The exclusion criteria for the study are outlined in **Table 1**. In total, 126 participants were recruited for the study; N=40 had previously diagnosed AF and N=86 had no known episodes of AF. From the whole patient cohort, we applied further exclusions to ensure data quality, minimize bias, and maintain consistency across samples, which resulted in a sub-sample of 16 patients for this study. The patients were matched into sinus-rhythm control or AF groups predominantly on gender (all were male), age (≥64), smoking status (all were never or ex-smokers), and BMI category (21-35 kg/m^2^). The age range was selected as AF patients tend to be older in general, and current smokers were excluded, as none of the AF patients were active smokers at the time of the study; this was done to avoid confounding effects related to smoking status. Restricting the cohort to men aged ≥64 years was a deliberate design choice to limit confounding by sex and age; it does not allow sex differences to be assessed. Thus, our study had 8 AF patients (N=3 Paroxysmal (pAF), and N=5 Persistent (persAF)) and 8 sinus-rhythm control patients (patients without a history of AF).

**Table 1.**
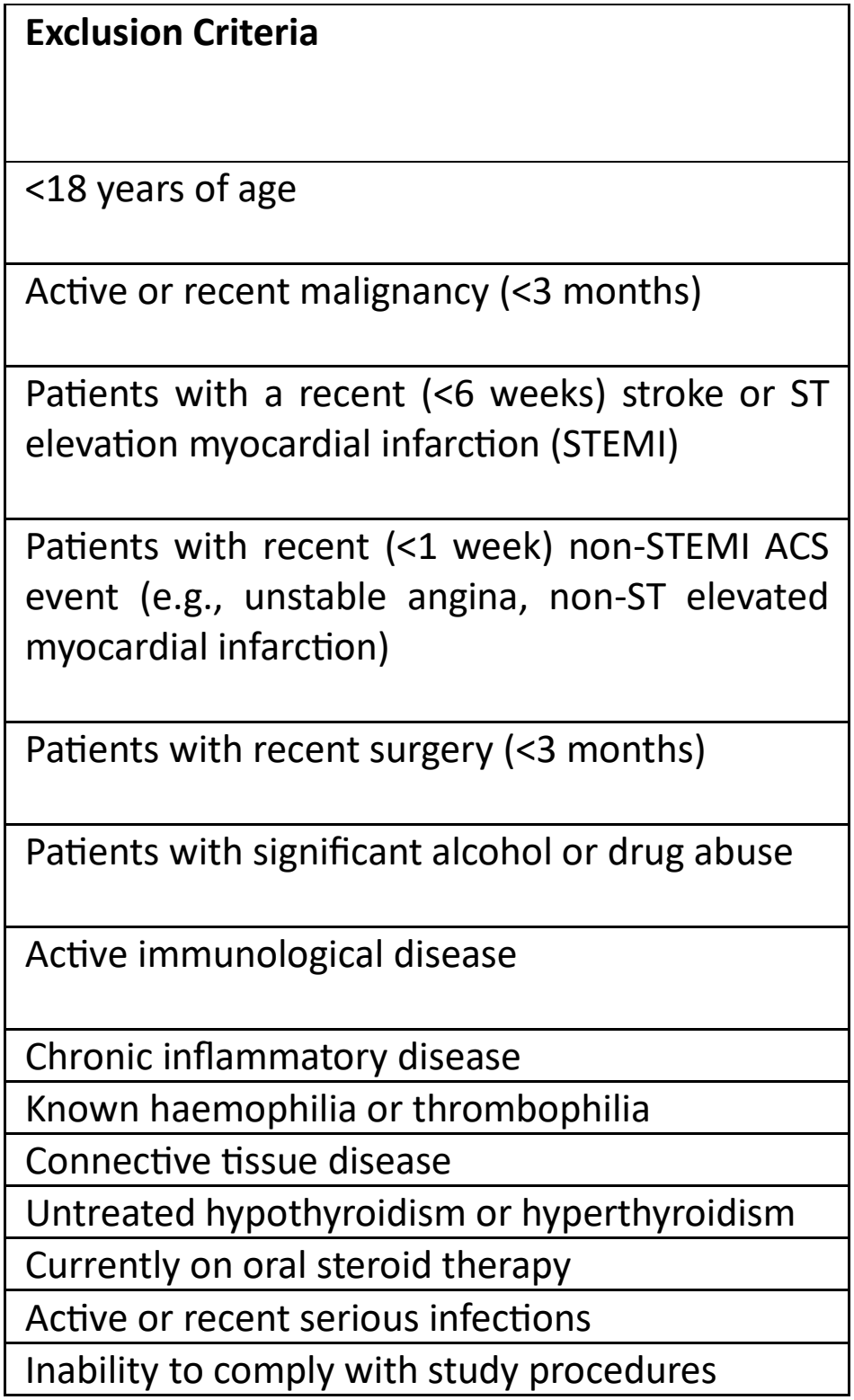
Details of the Exclusion Criteria for patient recruitment for the AF big picture study.

| **Exclusion Criteria** |
|---|
| <18 years of age |
| Active or recent malignancy (<3 months) |
| Patients with a recent (<6 weeks) stroke or ST elevation myocardial infarction (STEMI) |
| Patients with recent (<1 week) non-STEMI ACS event (e.g., unstable angina, non-ST elevated myocardial infarction) |
| Patients with recent surgery (<3 months) |
| Patients with significant alcohol or drug abuse |
| Active immunological disease |
| Chronic inflammatory disease |
| Known haemophilia or thrombophilia |
| Connective tissue disease |
| Untreated hypothyroidism or hyperthyroidism |
| Currently on oral steroid therapy |
| Active or recent serious infections |
| Inability to comply with study procedures |

### Histology processing and imaging

Right atrial tissue samples obtained from sinus rhythm controls and AF patient groups were fixed in 4% paraformaldehyde (PFA). Samples were dehydrated, cleared, and infiltrated with paraffin wax using a Leica ASP300S tissue processor. Dehydration was carried out through a graded ethanol series comprising 70% ethanol (30 min) and 90% ethanol (30 min), followed by four changes of 100% ethanol (5 min, 10 min, 10 min, and 20 min). Samples were then cleared in xylene through three sequential incubations (10 min, 20 min, and 30 min) before infiltration with paraffin wax across three stages (30 min, 1 h, and 2 h 30 min). Following processing, cassettes were removed from the tissue processor in molten wax and transferred to the warming chamber of the embedding station to prevent premature solidification. An appropriately sized mould was selected for each tissue sample, molten wax was dispensed into the mould, and the tissue was positioned using warmed forceps. Samples were oriented and held in place on the cold spot of the embedding station until initial solidification was observed at the base of the mould. The labelled cassette was then placed on top of the mould and topped up with wax to secure it to the block, and the assembly was transferred to the cold plate to solidify fully. Once set, blocks were removed from the mould and trimmed of excess wax. Wax-embedded blocks were sectioned using a Leica RM2235 microtome. Blocks were clamped into the specimen holder and trimmed in 20 μm increments until the tissue of interest was reached, with wax debris periodically removed using a fine paintbrush. Blocks were then cooled on ice to improve section quality before being re-clamped and sectioned at 4.5 to 5 μm using the flywheel handle until non-curled ribbons were produced. Sections were floated onto a 37°C water bath to remove wrinkles, mounted onto glass microscope slides, and dried prior to staining. Sections were dewaxed and taken to water before staining in Weigert’s celestine blue for 5 minutes, followed by Mayer’s haemalum for 5 minutes and blueing in tap water for 6 minutes. Sections were then stained in a cytoplasmic stain (1% ponceau de xylidine in 1% acetic acid: 1% acid fuchsin in 1% acetic acid, 2:1) for 7 minutes, rinsed, and differentiated in 1% phosphomolybdic acid for 5 minutes. Sections were counterstained in 2% light green in 1% acetic acid for 5 minutes and differentiated in 1% acetic acid for 1–2 minutes to remove excess counterstain. Slides were blotted, dehydrated, cleared, and mounted. All stains were prepared in-house from powder (Merck) (Drury & Wallington, Carleton’s Histological Technique, 5th edition). In Masson’s Trichrome staining, collagen appears bluish green, myocytes, red blood cells, fibrin and cytoplasmic granules appear red and nuclei appear blue-black. Following staining, the slides were imaged with a Zeiss Axioscan Z1 and it was a 20x objective with a 0.8 aperture.

### Automated image analysis of relative connective tissue content

CZI image files from Masson’s trichrome-stained patient samples were converted to PNG format using Zen Lite software, with a single PNG generated per histological section to avoid overestimation from duplicate images.

Image segmentation was performed in MATLAB 2025b using the Image Processing Toolbox. Each Masson’s trichrome-stained histological image (Figure 1A) was converted to greyscale, and edges were identified from zero-crossings in intensity. A tissue mask was then generated by binary dilation, hole filling, and related morphological operations (Figure 1B, and Supplementary Figure 1A(i)). For connective tissue segmentation, the masked RGB image was subjected to a decorrelation stretch, followed by adaptive histogram equalisation of the lightness component to improve discrimination between tissue types and reduce the effect of staining variability across sections. The red, green, and blue channels were used as input features for k-means clustering, with resulting clusters classified as connective tissue, cardiomyocytes, or other cardiac tissue (Supplementary Figure 1A(ii)). Tissue composition was quantified as the proportion of pixels belonging to each category within the region of interest (Supplementary Figure 1A(iii)). Segmentation was carried out using custom automated algorithms (Supplementary Figure 1). For each patient group, PNG images were stored in a directory labelled "data", and analysis was run using the “script_segment” command, generating an Excel output containing the percentage of cardiomyocytes, connective tissue, other tissue, and relative connective tissue content. Data can be accessed at https://figshare.com/s/4006a1ec5ebb9243b030. High-resolution visualisations of Masson’s trichrome staining were produced using the “visresults_highres” command (Supplementary Figure 1B), with cardiomyocytes labelled in blue and connective tissue in yellow (Figure 1C). All MATLAB-derived outputs were subsequently analysed in RStudio4.5.2.

**Figure 1.**
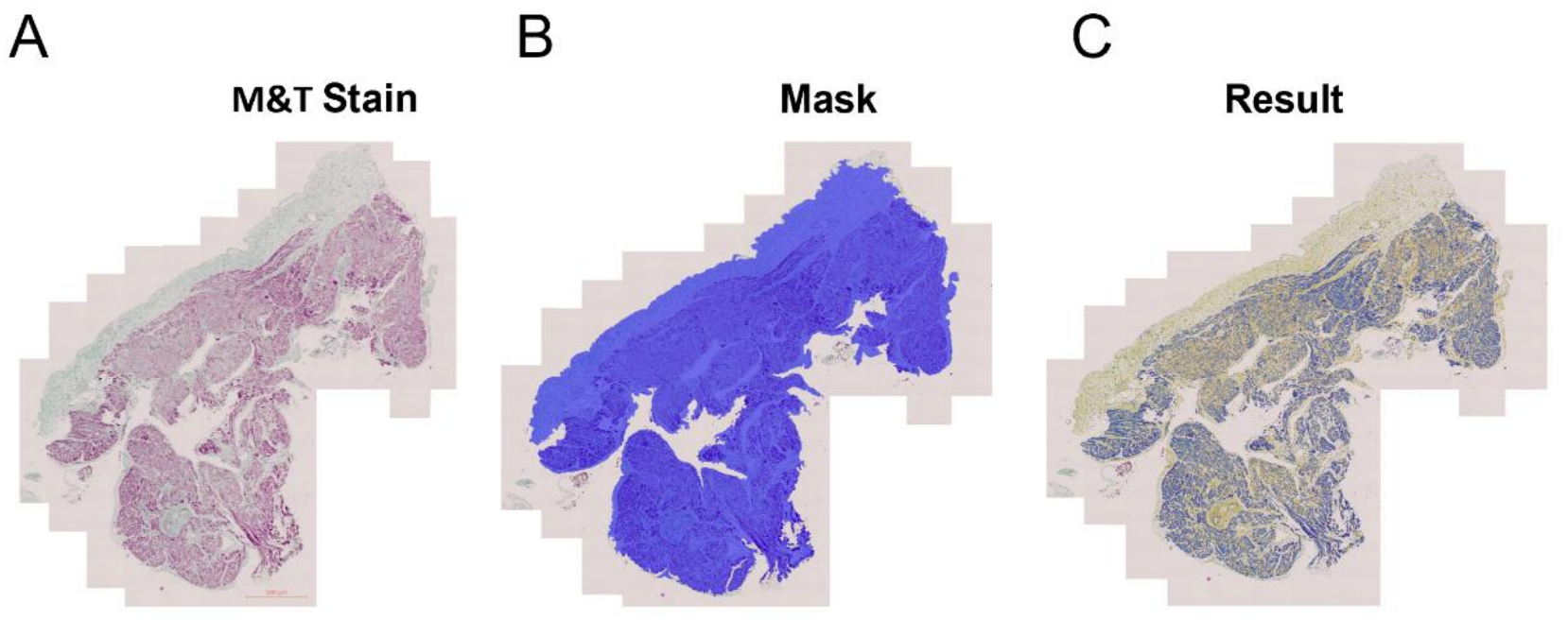
Outputs of MATLAB-based quantification of tissue types. **A)** Original histology image used as input for tissue-type quantification; scale bar, 500 µm. **B)** Tissue mask generated by binary dilation, hole filling, and related morphological operations, used to define the region of interest (ROI) for analysis. **C)** High-resolution visualisation of Masson’s trichrome staining, with cardiomyocytes labelled blue and connective tissue labelled yellow.

### Manual endomysial image analysis of Masson’s Trichrome-stained histology slides

All Masson’s trichrome-stained histology images were analysed in ZEN v3.12 (ZEN lite) software. The technician performing the histological analysis was blinded to patient group allocation to prevent observer bias and was trained as described below. For each tissue slice, 2–10 representative regions of interest (ROIs) were selected on the basis of containing individual myocytes with well-defined borders (Figure 2A); the number of measurements taken per patient slice is shown in Table 2. Measurements were made manually, so the number per slice reflects the number of eligible myocyte pairs and not an exhaustive sampling of each slice.

**Figure 2.**
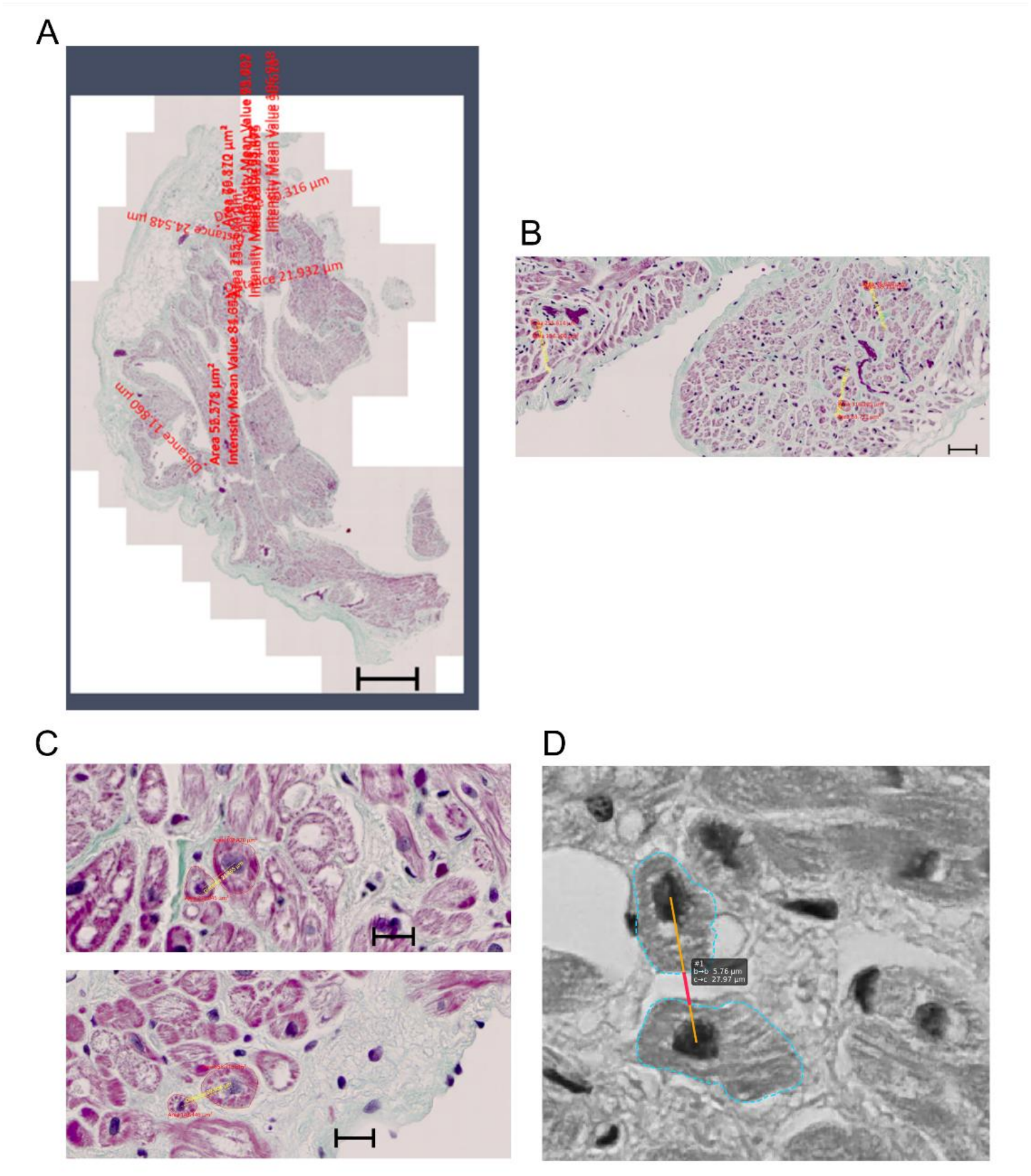
Representative histology analysis conducted in ZEN Lite for the sinus rhythm control group. **A)** Panel A shows the segmented and annotated image as it appears in ZEN Lite; the red text is the software’s automatic measurement labels (area, intensity mean value and distance), and the annotated file is saved for future analysis. All measurements performed for a representative sinus rhythm control sample, saved as CZI files, scale bar, 500 µm. Blue-green indicates collagen, pink indicates myocytes, and dark purple indicates cell nuclei. A zoomed-in view of these measurements is shown on the right; scale bar, 50 µm. **B&C)** Manually traced cell border (red) and nuclei-nuclei distance (yellow) for two adjacent myocytes. Cell area and nuclei-nuclei distance are expressed in µm^2^ and µm, respectively; scale bars, 20 µm. **D)** Cell boundary-boundary distances (highlighted red) are calculated along the vector between manually annotated nuclei centres (orange line).

**Table 2:** Number of histology slices analysed and total measurements per patient group, quantified using ZEISS ZEN lite software. For each patient (N), 2–3 histology slices (n) were analysed, with n = 20 for control, n = 12 for persAF, and n = 7 for pAF, giving a total of 303 individual measurements across N = 16 patients. Measurements were made manually in selected regions of interest.

| Patient (N) | Type | Slice (n) number | Measurements |
|---|---|---|---|
| 1 | Control | 1 | 10 |
| 1 | Control | 2 | 12 |
| 1 | Control | 3 | 15 |
| 2 | Control | 1 | 2 |
| 2 | Control | 2 | 2 |
| 3 | Control | 1 | 10 |
| 3 | Control | 2 | 10 |
| 3 | Control | 3 | 14 |
| 4 | Control | 1 | 10 |
| 4 | Control | 2 | 12 |
| 5 | persAF | 1 | 9 |
| 5 | persAF | 2 | 10 |
| 6 | Control | 1 | 4 |
| 6 | Control | 2 | 4 |
| 6 | Control | 3 | 3 |
| 7 | Control | 1 | 9 |
| 7 | Control | 2 | 10 |
| 7 | Control | 3 | 10 |
| 8 | persAF | 1 | 4 |
| 8 | persAF | 2 | 2 |
| 8 | persAF | 3 | 5 |
| 9 | Control | 1 | 6 |
| 9 | Control | 2 | 6 |
| 10 | pAF | 1 | 10 |
| 10 | pAF | 2 | 10 |
| 11 | pAF | 1 | 9 |
| 11 | pAF | 2 | 9 |
| 11 | pAF | 3 | 6 |
| 12 | persAF | 1 | 10 |
| 12 | persAF | 2 | 10 |
| 12 | persAF | 3 | 7 |
| 13 | pAF | 1 | 3 |
| 13 | pAF | 2 | 3 |
| 14 | Control | 1 | 11 |
| 14 | Control | 2 | 9 |
| 15 | persAF | 1 | 10 |
| 15 | persAF | 2 | 7 |
| 16 | persAF | 1 | 5 |
| 16 | persAF | 2 | 5 |

To exclude errors arising from oblique cross-sectioning or longitudinal branching of myocytes (Maesen, Verheule et al. 2022), only transversely oriented myocytes with clearly defined borders and a distinct colour contrast between sarcoplasm and nuclei were selected for measurement. Within each ROI, the contour spline tool in Zen Lite was used to manually trace the cross-sectional area (µm^2^) of two adjacent myocytes and mark on the nucleus centres. A representative example of these measurements is shown in Figure 2B and 2C. A python script (see Data Availability) was written to analyse the annotated CZI files to extract cell areas and determine the nucleus-nucleus distance and inter-boundary distance within these nucleus-nucleus lines (Figure 2D), confirming that the areas and inter-nuclear distances agreed with direct manual export from Zen Lite.

Data from each histology slice were treated as a single technical replicate (n = 1); the reported n therefore corresponds to the number of slices analysed per group, while N denotes the number of patients, with one patient representing N = 1. Histological analysis was performed on two to three tissue sections per patient (n = 2–3 technical replicates). In total, N = 16 and n = 39, comprising N = 8 controls and N = 8 AF patients (N = 3 paroxysmal AF, N = 5 persistent AF). Table 2 shows the number of measurements done on each slice from every patient. Where possible, ROI location was kept consistent across slices from the same patient. Annotated slices were saved as CZI files for reference (Figure 2A), and raw measurements were exported as Excel files for statistical analysis.

### Training and blinded verification of manual segmentation

Training in manual segmentation and measurement in ZEN Lite was provided to the technician using blinded data (approx. 6 sections), and the trainer was also blinded to patient group allocation. Before the full dataset was segmented in ZEN Lite, the trainer measured a small sample, and these measurements were correlated with those obtained by the technician to confirm concordance. The full dataset was then segmented by the technician, blinded to group allocation.

## DATA ANALYSIS AND STATISTICS

Comparison of groups (control, paroxysmal AF and persistent AF): Data were analysed using R statistical software (Version 4.5.2) within the RStudio integrated development environment (version 2025.09.2+418), with the readxl and FSA packages used for data import and Dunn’s test, respectively. Because RelCT was measured on several slices per patient, values were averaged within each patient so that each patient contributed one observation to these tests. Due to the small, unequal sample sizes (N = 8, 5, 3 patients), a non-parametric approach was utilized.

The overall difference in scores among the three experimental groups was evaluated using a Kruskal-Wallis test. Post-hoc pairwise comparisons were subsequently conducted using a Dunn’s test with a Holm adjustment. Because the omnibus test was not significant, the post-hoc comparisons are reported as exploratory.

Comparison of control and combined AF: Due to the small sample size a test for normality was not performed, and a non-parametric Mann-Whitney U test was performed (two-sided Wilcoxon rank-sum test with continuity correction and normal approximation, using the wilcox.test function). A two-sided p < 0.05 was considered statistically significant.

To allow for there being multiple measurements per slice and multiple slices per patient, a linear mixed-effects regression model fitted in R with the lme4 package, with slices nested within patients and measurements nested within slices (a random intercept for each patient/slice combination) was used to account for the correlation between repeated measurements on the same slice. Table 2 summarises the number of measurements per slice and the number of slices per patient stratified by subgroup type, pAF, persAF and control. Group (persAF and pAF) was entered as a fixed effect. Four models were fitted: Model 1 included all observations and compared persAF and pAF with control (reference); Model 2 compared persAF with control (pAF observations excluded); Model 3 compared pAF with control (persAF observations excluded); and Model 4 compared persAF with pAF (control observations excluded; pAF as reference). Manual measurements were obtained by a trained technician blinded to group allocation, after a blinded trainer had correlated measurements from a small sample with those of the technician (see Methods). Because the pAF group comprised three patients, comparisons involving pAF were considered exploratory. Models 1–4 were fitted separately without adjustment for multiple comparisons and are interpreted as exploratory.

## DATA AVAILABILITY

ZENlite annotated images are available on Figshare (https://doi.org/10.6084/m9.figshare.34065699). All MATLAB scripts and MATLAB data outputs supporting this study are also available on Figshare (https://figshare.com/s/4006a1ec5ebb9243b030). Python code for analysing ZEN lite annotations is on GitHub at https://github.com/mirams/endomysial.

## RESULTS

### Relative connective tissue content shows a non-significant trend towards being higher in the paroxysmal AF subgroup, but not in persistent AF or AF overall

Automated MATLAB segmentation of Masson’s trichrome-stained atrial sections was used to quantify the relative connective tissue area (RelCT) in control, pAF, and persAF patients (Figure 3A). Quantitative analysis of RelCT revealed a trend towards differences among the three groups (Kruskal-Wallis test: χ² = 5.69, df = 2, p = 0.058) (Figure 3Bi). Median (Q1–Q3) RelCT was 55.96% (45.44–57.50) in controls, 59.73% (59.66–60.12) in pAF and 56.71% (54.37–57.92) in persAF, and 58.75% (56.12–59.64) for combined AF (N = 8). Post hoc Dunn’s testing showed that the comparison between control and pAF samples displayed the strongest trend towards significance (adjusted p = 0.056), whereas no significant differences were detected between pAF and persAF samples (adjusted p = 0.121) or between control and persAF samples (adjusted p = 0.699). These findings indicate a tendency towards increased connective tissue content in pAF tissue, whereas connective tissue content in persAF samples was comparable to controls (Figure 3Bi).

**Figure 3:**
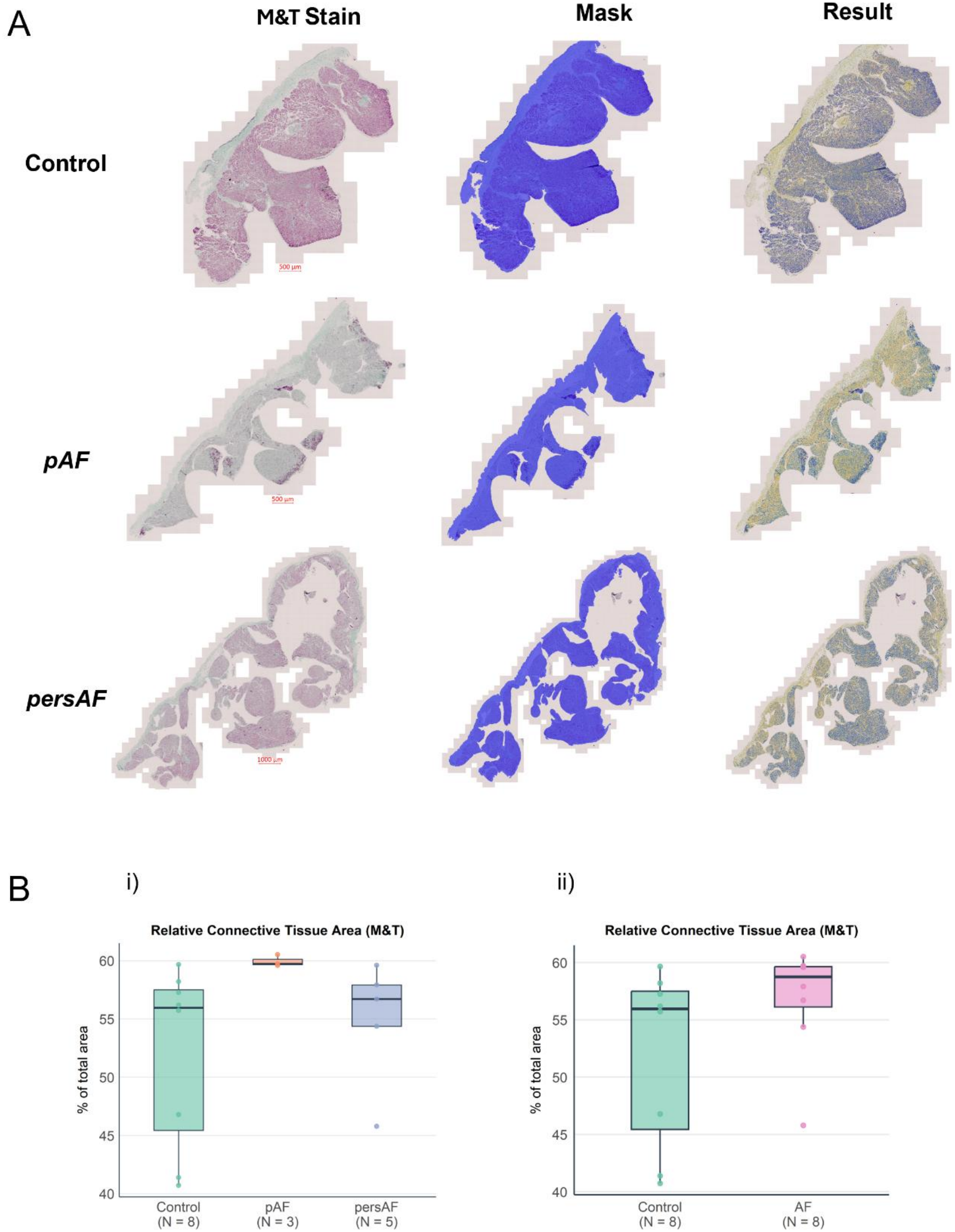
Quantification of relative connective tissue area (RelCT) in atrial tissue from control, paroxysmal AF (pAF), and persistent AF (persAF) patients. A) Representative Masson’s trichrome-stained atrial sections and corresponding MATLAB image analysis workflow. For each group (control, pAF, and persAF), the original histological section (left), tissue mask generated for analysis (centre), and segmented output image (right) are shown. Cardiomyocytes are identified in blue and connective tissue in yellow in the segmented images. B) Quantification of relative connective tissue area (RelCT, % tissue area). Mean RelCT values were calculated for each patient from all analysed tissue sections and used for subsequent statistical analysis. Bi) Comparison of RelCT among control (N = 8), pAF (N = 3), and persAF (N = 5) groups. Differences were assessed using a Kruskal-Wallis test followed by Dunn’s multiple-comparisons test. A trend towards an overall group difference was observed (χ^2^ = 5.69, p = 0.058), with the strongest trend between control and pAF samples (adjusted p = 0.056). No significant differences were detected between pAF and persAF (adjusted p = 0.121) or control and persAF (adjusted p = 0.699). Bii) Comparison of RelCT between combined AF samples (N = 8) and controls (N = 8). No significant difference was detected (Mann-Whitney U test, W = 46, p = 0.156). Data are displayed as box-and-whisker plots with individual patient values overlaid; boxes represent the interquartile range, the centre line indicates the median, and whiskers represent the data range. N = biological replicates (patients).

To determine whether connective tissue content was altered when AF samples were considered as a single cohort, pAF and persAF samples were combined and compared with controls (Figure 3Bii). This analysis did not identify a significant difference in RelCT between AF and control tissue (Mann-Whitney U test, W = 46, p = 0.156), suggesting that any increase in connective tissue content is confined to the pAF subgroup rather than being a consistent feature across all AF samples; given the small subgroup and the non-significant comparisons, this observation is exploratory.

### Cardiomyocytes cross-sectional area is variable across groups, with a subset of persistent AF patients showing marked hypertrophy

Manual measurement of cardiomyocyte cross-sectional area was performed across control, pAF, and persAF patients (Figure 4). Considerable variability in cell area was observed both within and between patients across all three groups, evident at the level of individual slices and individual patients (Figure 4, top and bottom left panels). When pooled by group, cell area distributions in control and pAF patients were broadly similar in range and spread. In contrast, the persAF group displayed a wider overall distribution, with a subset of patients showing markedly larger cardiomyocyte cross-sectional areas than seen in the other two groups (Figure 4, bottom right panel). This suggests that while cardiomyocyte hypertrophy is not a uniform feature of persistent AF, it is present in a subset of persAF patients.

**Figure 4.**
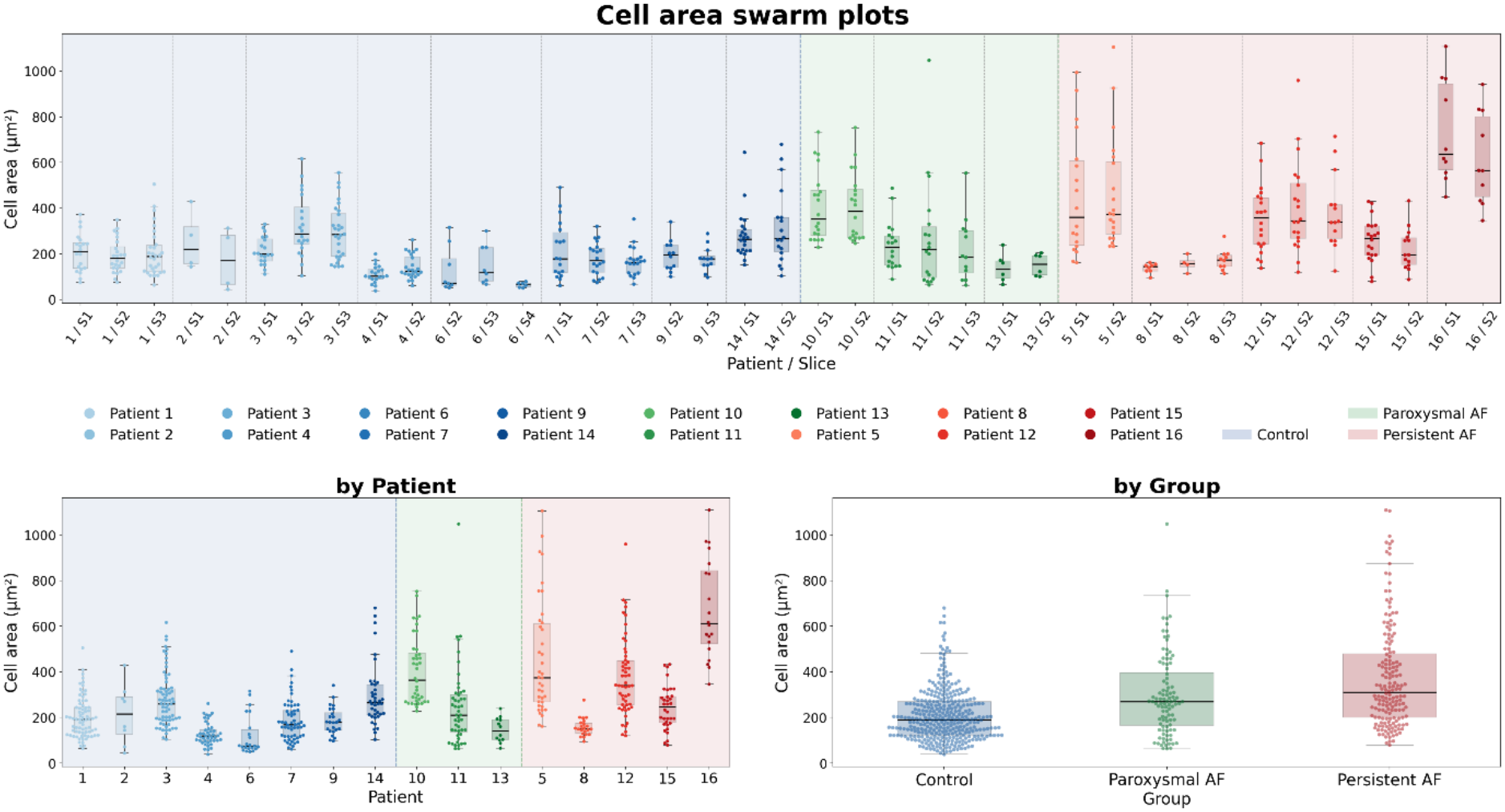
Cardiomyocyte cross-sectional area measurements derived from Masson’s trichrome-stained histology, by slice, patient, and disease group. Cross-sectional area (µm²) of individual myocytes was calculated from CZI annotation files produced by ZEN lite. **(Top)** Swarm and box plots showing cell area distributions for each individual histology slice, grouped by patient and ordered by disease group (blue, control; green, paroxysmal AF; red, persistent AF). **(Bottom left)** Cell area distributions pooled by patient, with individual patients coloured by disease group. **(Bottom right)** Cell area distributions pooled by disease group (control, paroxysmal AF, persistent AF). For all box plots, the centre line indicates the median, box limits indicate the interquartile range, and whiskers indicate the range (excluding outliers that are outside the first to third quartiles by more than 1.5x the inter-quartile range); individual data points represent all single myocyte measurements.

### Boundary-boundary distance between adjacent myocytes shows overlapping distributions across control and AF groups

Boundary-boundary distance between adjacent cardiomyocytes was manually measured across control, pAF, and persAF patients (Figure 5). As observed for cell area, boundary-boundary distance varied considerably between patients within each group (Figure 5, top and bottom left panels). At the group level, the overall distributions of boundary distance were broadly comparable between control, pAF, and persAF, with substantial overlap and no clear separation between groups (Figure 5, bottom right panel). This suggests that boundary-boundary distance does not distinguish AF subtype from control in this dataset.

**Figure 5.**
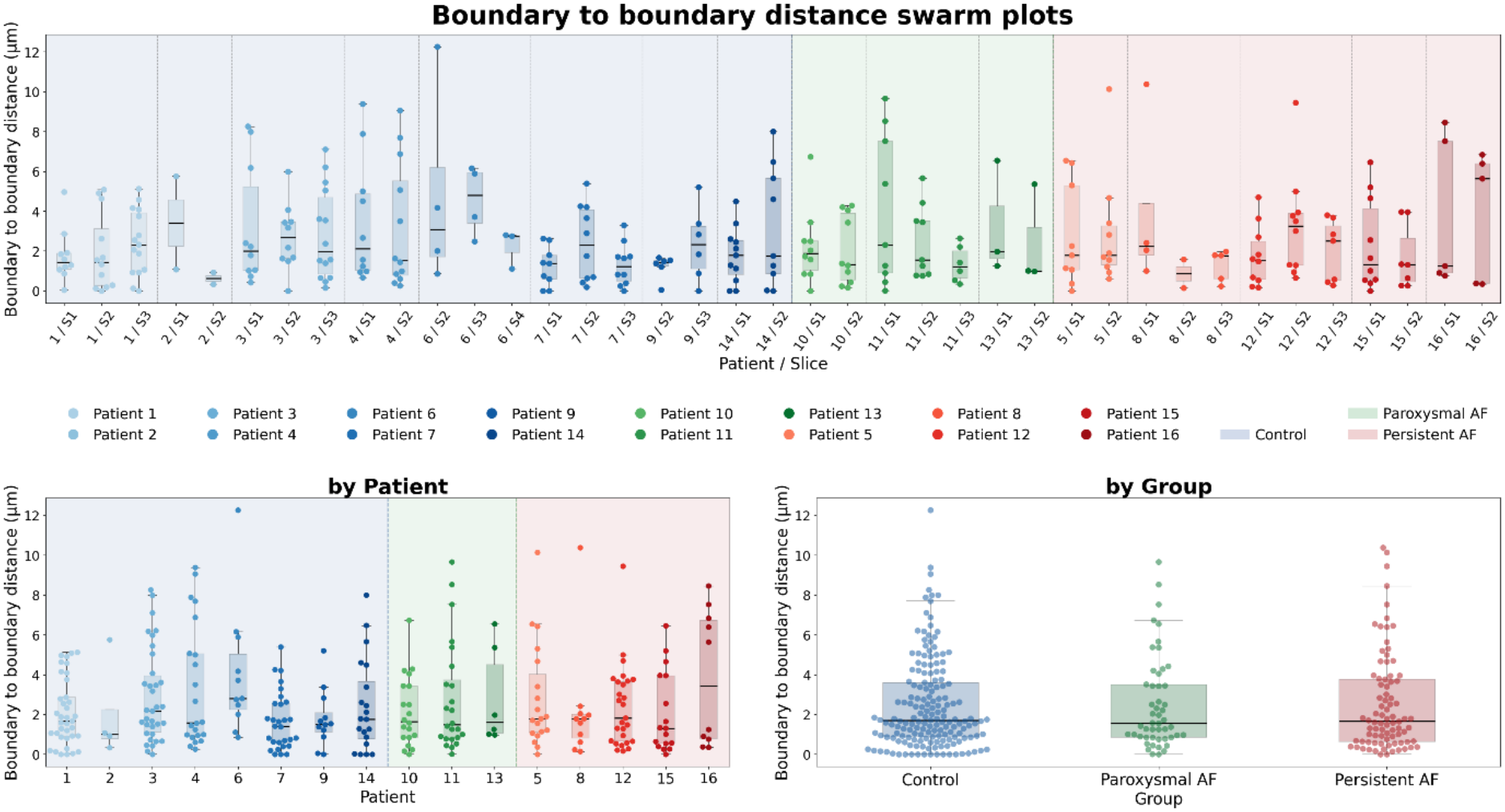
Boundary-boundary distance measurements between adjacent myocytes, by slice, patient, and disease group. Boundary-boundary distance (µm) was calculated between adjacent myocyte pairs based on CZI annotation files produced in ZEN lite. **(Top)** Swarm and box plots showing boundary distance distributions for each individual histology slice, grouped by patient and ordered by disease group (blue, control; green, paroxysmal AF; red, persistent AF). **(Bottom left)** Boundary distance distributions pooled by patient, with individual patients coloured by disease group. **(Bottom right)** Boundary distance distributions pooled by disease group (control, paroxysmal AF, persistent AF). For all box plots, the centre line indicates the median, box limits indicate the interquartile range, and whiskers indicate the range (excluding outliers that are outside the first to third quartiles by more than 1.5x the inter-quartile range); individual data points represent all the cell boundary-boundary distance measurements.

### Descriptive summary statistics show higher nucleus-to-nucleus distance and cell area with increasing AF severity

Summary statistics for nucleus-to-nucleus distance, cell area, and boundary-boundary distance are shown by group in Table 3 and Figure 6 (control, n = 169 observations; pAF, n = 50; persAF, n = 84). Mean nucleus-to-nucleus distance increased from 17.95 ± 4.84 µm in control to 20.29 ± 6.33 µm in pAF and 22.19 ± 7.96 µm in persAF, with a corresponding increase in cell area from 210.07 ± 113.35 µm^2^ in control to 298.08 ± 180.08 µm^2^ in pAF and 375.97 ± 229.86 µm^2^ in persAF. For both measurements, variability increased alongside the mean across groups. Mean boundary-boundary distance was more stable across groups (control: 2.47 ± 2.28 µm; pAF: 2.53 ± 2.32 µm; persAF: 2.55 ± 2.48 µm), with only a small increase in variability. These descriptive trends were formally tested using mixed-effects linear regression to account for the clustered structure of the data, as detailed next.

**Figure 6.**
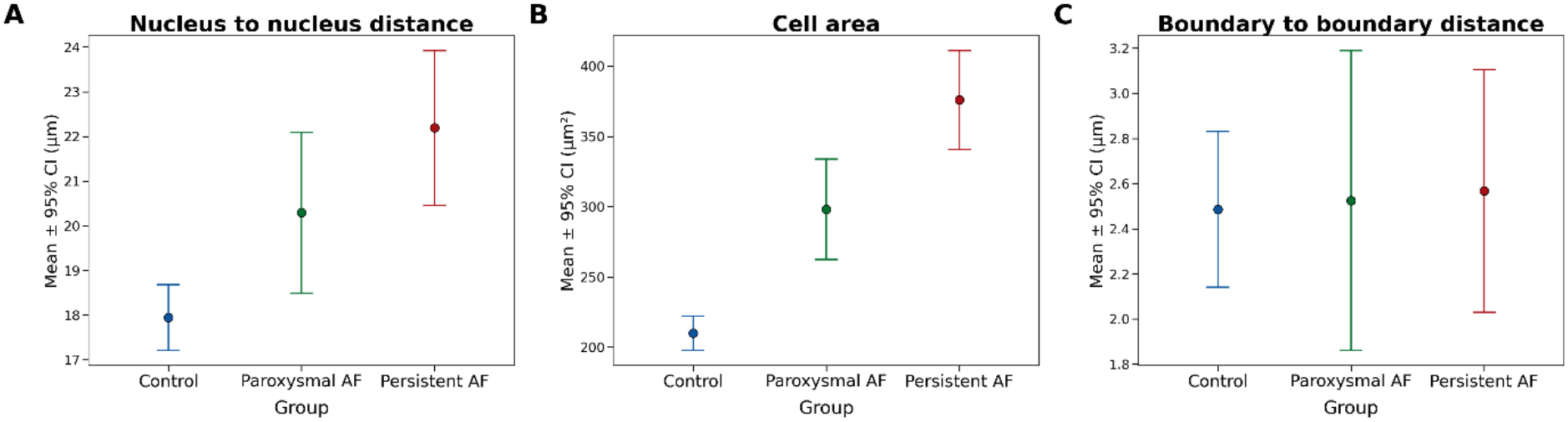
Structural remodelling is characterised by greater cardiomyocyte size and nucleus-to-nucleus distance, but not boundary-boundary distance, in persistent atrial fibrillation. (A) Mean nucleus-to-nucleus distance (Measurement 1, µm), (B) mean cardiomyocyte cross-sectional area (Measurement 2, µm^2^), and (C) mean boundary-boundary distance (µm) for control, paroxysmal AF (pAF), and persistent AF (persAF) groups. Points represent group means and error bars indicate 95% confidence intervals. Both nucleus-to-nucleus distance and cardiomyocyte area showed progressively higher means across disease groups, with the largest values in persAF; only the persAF differences from control were statistically significant in the mixed-effects models (Table 4). Error bars are descriptive and do not account for clustering within patients and slices. Boundary-boundary distance remained largely unchanged across groups.

**Table 3:** Descriptive summary statistics for nucleus-to-nucleus distance, cell area, and boundary-boundary distance by group. Values are shown as mean (standard deviation) for control, paroxysmal AF (pAF), and persistent AF (persAF) groups. Measurement 1, nucleus-to-nucleus distance (µm); Measurement 2, cell area (µm^2^); Boundary, boundary-boundary distance (µm). Total observations reflect the number of individual measurements per group across all patients and slices.

| Outcome | Control | pAF | persAF |
|---|---|---|---|
| Total observations | 169 | 50 | 84 |
| Measurement 1 mean (st dev) | 17.95 (4.84) | 20.29 (6.33) | 22.19 (7.96) |
| Measurement 2 mean (st dev) | 210.07 (113.35) | 298.08 (180.08) | 375.97 (229.86) |
| Boundary distance mean (st dev) | 2.47 (2.28) | 2.53 (2.32) | 2.55 (2.48) |

### Mixed-effects modelling confirms that nucleus-to-nucleus distance and cell area are increased in persistent AF, but not paroxysmal AF, relative to control

To account for the clustered structure of the data (repeated measurements within slices, and repeated slices within patients), multilevel random effects linear regression models were used to compare nucleus-to-nucleus distance (Measurement 1), cell area (Measurement 2), and boundary-boundary distance between control, pAF, and persAF groups, with a random intercept for each patient/slice combination (Table 2).

In Model 1, which included all observations (control as reference group vs. pAF vs. persAF, entered in model as two dummy binary indicator values), persAF showed a statistically significant increase relative to control for both nucleus-to-nucleus distance (β = 3.98, SE = 1.39, p = 0.004) and cell area (β = 137.10, SE = 34.93, p < 0.001). In contrast, pAF did not differ significantly from control for either measurement (nucleus-to-nucleus distance: β = 1.77, SE = 1.72, p = 0.31; cell area: β = 56.17, SE = 51.73, p = 0.29). Neither persAF nor pAF differed significantly from control for boundary-boundary distance (persAF: β = 0.09, p = 0.79; pAF: β = 0.06, p = 0.88) (Table 4A).

**Table 4A:** Outcome Model 1.

| Predictor Variable | Outcome Measure | Regression Coefficient | Standard Error | Significance level |
|---|---|---|---|---|
| pAF<br>persAF<br>Intercept | Measurement 1 | 1.77<br>3.98<br>17.71 | 1.72<br>1.39 | p = 0.31<br>p = 0.004 |
| pAF<br>persAF<br>Intercept | Measurement 2 | 56.17<br>137.10<br>210.93 | 51.73<br>34.93 | p = 0.29<br>p < 0.001 |
| pAF<br>persAF<br>Intercept | Boundary | 0.06<br>0.09<br>2.47 | 0.38<br>0.31 | p = 0.88<br>p = 0.79 |

**Table 4B:** Outcome Model 2.

| Predictor Variable | Outcome Measure | Regression Coefficient | Standard Error | Significance level |
|---|---|---|---|---|
| persAF<br>Intercept | Measurement 1 | 1.98<br>17.70 | 0.72 | p = 0.01 |
| persAF<br>Intercept | Measurement 2 | 67.00<br>211.86 | 20.20 | p < 0.001 |
| persAF<br>Intercept | Boundary | 0.04<br>2.47 | 0.16 | p = 0.79 |

**Table 4C:** Outcome Model 3.

| Predictor Variable | Outcome Measure | Regression Coefficient | Standard Error | Significance level |
|---|---|---|---|---|
| pAF<br>Intercept | Measurement 1 | 1.89<br>17.76 | 1.28 | p = 0.15 |
| pAF<br>Intercept | Measurement 2 | 68.01<br>201.81 | 34.66 | p = 0.06 |
| pAF<br>Intercept | Boundary | 0.05<br>2.47 | 0.39 | p = 0.89 |

**Table 4D:**
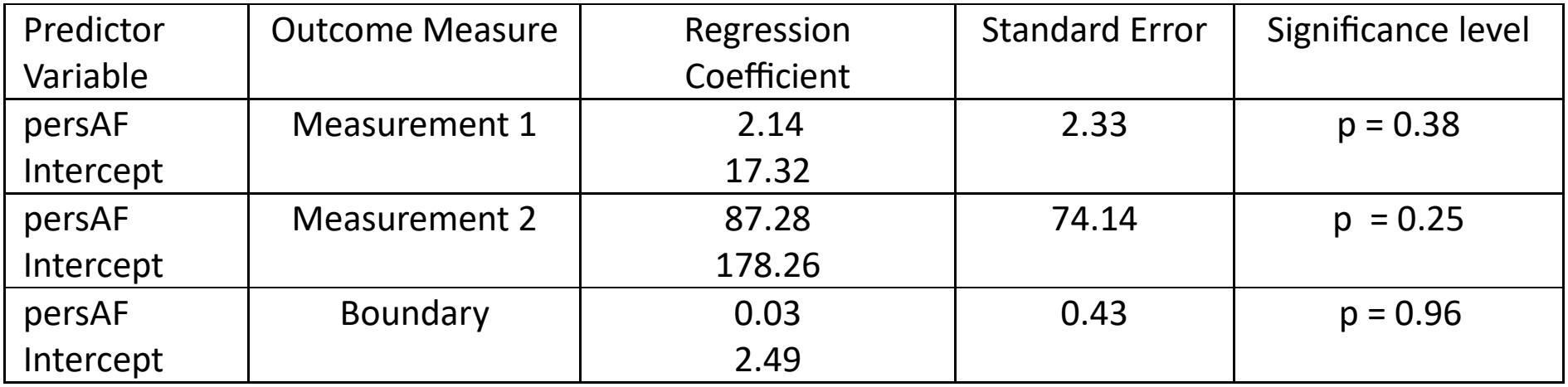
Outcome Model 4.

| Predictor Variable | Outcome Measure | Regression Coefficient | Standard Error | Significance level |
|---|---|---|---|---|
| persAF<br>Intercept | Measurement 1 | 2.14<br>17.32 | 2.33 | p = 0.38 |
| persAF<br>Intercept | Measurement 2 | 87.28<br>178.26 | 74.14 | p = 0.25 |
| persAF<br>Intercept | Boundary | 0.03<br>2.49 | 0.43 | p = 0.96 |

These findings were confirmed in Model 2, which restricted the comparison to persAF versus control only (pAF observations excluded, n = 253). PersAF remained significantly increased relative to control for nucleus-to-nucleus distance (β = 1.98, SE = 0.72, p = 0.01) and cell area (β = 67.00, SE = 20.20, p < 0.001), with no significant difference in boundary distance (β = 0.04, SE =0.16, p = 0.79) (Table 4B).

### Cell area shows a borderline increase in paroxysmal AF when analysed independently of persistent AF

Model 3 compared pAF against control alone (persAF observations excluded, n = 219). Nucleus-to-nucleus distance did not differ significantly between pAF and control (β = 1.89, SE = 1.28, p = 0.15), nor did boundary distance (β = 0.05, SE = 0.39, p = 0.89). However, cell area showed a borderline, non-significant increase in pAF relative to control (β = 68.01, SE = 34.66, p = 0.06), suggesting a possible trend that did not reach statistical significance, potentially reflecting the smaller sample size in the pAF group (Table 4C).

### Persistent and paroxysmal AF do not differ significantly from one another for any measurement (exploratory)

Model 4 compared persAF directly against pAF (control observations excluded, n = 134, pAF as reference group). No statistically significant differences were found between the two AF subtypes for cell area (β = 87.28, SE = 74.14, p = 0.25), nucleus-to-nucleus distance (β = 2.14, SE = 2.33, p = 0.38) or boundary distance (β = 0.03, SE = 0.43, p = 0.96). Because the pAF group comprised three patients, this comparison is exploratory and has limited power (Table 4D).

## DISCUSSION

The present study applied automated and manual morphometry to routine Masson’s trichrome sections of right atrial tissue from a sex- and age-restricted cohort. Persistent AF was characterized predominantly by cardiomyocyte hypertrophy, reflected by increased cell area and nucleus-to-nucleus distance. Relative connective tissue content did not differ between control and AF as a group and showed only a non-significant trend towards being higher in the small pAF subgroup (N = 3), which we regard as exploratory. In contrast, boundary-boundary distance between adjacent cardiomyocytes did not differ significantly between groups. Together, these findings highlight the importance of examining cellular-scale architecture rather than relying solely on global measures of fibrosis.

Previous studies have established that structural remodelling is a central feature of AF progression, although the nature of the most important remodelling processes remains debated (Maesen, Verheule et al. 2022). In their comprehensive electrophysiological and histological study, Maesen et al., (Maesen, Verheule et al. 2022) demonstrated that patients with persistent AF exhibit substantially greater conduction complexity than patients with paroxysmal AF or acutely induced AF. Importantly, they found that overall fibrosis was not significantly associated with AF complexity, whereas endomysial fibrosis, quantified as increased myocyte-to-myocyte separation, showed a moderate correlation with disturbed conduction patterns (r = 0.57). These findings led to the conclusion that the microstructural organisation of connective tissue, rather than the total amount of fibrosis present, is a key determinant of the AF substrate.

Our findings are consistent with aspects of these observations (Maesen, Verheule et al. 2022). Like Maesen et al., (Maesen, Verheule et al. 2022), we did not observe evidence that greater overall connective tissue burden was associated with more advanced AF. Relative connective tissue content did not differ between controls and AF as a group or between controls and persAF; the numerically higher value in pAF was non-significant, confined to a small subgroup (N = 3), and should be interpreted cautiously. We therefore do not infer a stage-specific pattern of connective tissue change from these data. Such findings support the growing recognition that structural remodelling in AF is multifaceted and cannot be adequately described by a single measure of fibrosis or connective tissue abundance (Schotten, Verheule et al. 2011, Schotten, Goette et al. 2025). Indeed, experimental and human studies has demonstrated that the spatial distribution of fibrosis, particularly endomysial fibrosis disrupting lateral myocyte coupling, is more important for arrhythmogenic conduction than the overall quantity of fibrotic tissue (Verheule, Tuyls et al. 2013, Maesen, Verheule et al. 2022).

A particularly interesting aspect of our study is the distinction between nucleus-to-nucleus distance and boundary-boundary distance measurements. Although nucleus-to-nucleus distance increased significantly in persAF, boundary-boundary distance remained unchanged across all groups. This suggests that the increased spacing between nuclei is likely driven primarily by cardiomyocyte enlargement rather than expansion of the extracellular space between adjacent cells in the samples analysed. In contrast to the findings of Maesen et al., (Maesen, Verheule et al. 2022) who reported increased endomysial separation associated with AF complexity, which we did not measure, our data do not provide evidence for significant widening of the intercellular space in persistent AF. Instead, the structural changes observed appear to reflect cellular hypertrophy rather than increased connective tissue deposition between neighbouring cardiomyocytes. Boundary-boundary distance was measured manually on two-dimensional paraffin sections from adjacent myocyte pairs and may be insensitive to subtle changes in intercellular spacing. In addition, increased endomysial fibrosis has been reported only in the outer 0.5–1 mm of the epicardium (Verheule, Tuyls et al. 2013). A layer-restricted change of this kind can be missed when values are averaged across the whole wall, as with whole-slide RelCT, and sampling depth was not measured in this study (see Limitations).

The observed hypertrophic remodelling in persAF is consistent with previous reports. Maesen et al., (Maesen, Verheule et al. 2022) reported, on haematoxylin and eosin sections, larger myocyte diameters in persistent AF than in acutely induced AF, although myocyte diameter did not correlate with AF complexity. Similarly, in our cohort, cardiomyocyte cross-sectional area was progressively higher from control to pAF and persAF, with mixed-effects modelling confirming a significant increase in persistent AF. Mean cell area was approximately 42% greater in pAF and 79% greater in persAF compared with controls (unadjusted means; model-based differences were smaller, Tables 3 and 4), while nucleus-to-nucleus distance was also greatest in persAF. In an exploratory direct comparison, persAF and pAF did not differ significantly in cell area (p = 0.25), but with only three pAF patients this comparison has limited power and cannot exclude a difference. These findings are compatible with cardiomyocyte hypertrophy being a feature of persistent AF remodelling, although this requires confirmation in larger cohorts. Left atrial myocyte hypertrophy has been reported in patients with an AF history, whereas right atrial myocyte diameter did not differ between clinically defined atrial cardiomyopathy stages, so chamber and patient definitions should be considered when comparing studies (Winters, Kawczynski et al. 2026).

Cardiomyocyte hypertrophy has also been described as a distinct histological phenotype of atrial cardiomyopathy. In a multicentre cohort of left and right atrial appendages stained with WGA, men had larger left atrial cardiomyocytes and hypertrophic features were more common in men, whereas fibrotic features were more common in women, in patients with persistent AF and in those with heart failure (Winters, Isaacs et al. 2023). Sex may therefore influence the balance between hypertrophic and fibrotic remodelling; because our cohort comprised only men, our design restricts this source of variation but cannot test sex effects. Those studies differed from ours in tissue source, stain and measures (for example, cell-to-cell distance by WGA as a measure of endomysial fibrosis), and we have not made a quantitative comparison with their values. Our automated RelCT reflects total connective tissue and our manual boundary-boundary distance is a proxy for intercellular spacing, so we cannot determine whether endomysial fibrosis differs between groups in our cohort. The contribution of this study is methodological: it shows that routine Masson’s trichrome sections can support automated whole-slide and blinded manual cellular morphometry in a restricted cohort. Potential advantages of this approach include the wide availability of routine histology and conventional light microscopy, and the possibility of analysing existing datasets, such as stored stained sections or image collections, retrospectively. A same-section comparison of these measures with WGA-based endomysial quantification would show how far they agree and is a logical next step.

Taken together, our results suggest that cardiomyocyte enlargement, rather than widening of the intercellular space or a higher overall connective tissue content, is potentially a principal morphological difference associated with persistent AF in this cohort. Whether connective tissue content differs at earlier stages of AF cannot be resolved with a pAF subgroup of three patients. Meanwhile, the specific microstructural arrangement of connective tissue, particularly endomysial fibrosis, may be more important for electrophysiological dysfunction than the total amount of connective tissue present. This framework could help reconcile why gross connective tissue measurements often show inconsistent associations with AF severity while measures of cellular architecture and tissue organisation appear to correlate more closely with functional abnormalities (Maesen, Verheule et al. 2022). As this study was limited to structural analysis, the functional implications of the observed remodelling remain unclear. Future studies integrating quantitative histology with electrophysiological assessment, and potentially super-resolution imaging of intercellular coupling, may help determine how alterations in myocyte morphology, intercellular spacing, and fibrotic microarchitecture contribute to AF maintenance.

In conclusion, automated and manual morphometry of routine Masson’s trichrome sections, applied to a sex- and age-restricted cohort, identified larger cardiomyocyte area and nucleus-to-nucleus distance in persistent AF, without a corresponding change in boundary-boundary distance or in relative connective tissue content for AF overall. Findings in pAF (N = 3), including the exploratory direct comparison of persAF with pAF, require confirmation in larger cohorts. In agreement with previous work, our findings suggest that overall connective tissue burden alone may inadequately describe AF-associated remodelling. Instead, cellular morphology and the spatial organisation of myocardial tissue merit further investigation as markers of AF-associated remodelling in larger cohorts.

## LIMITATIONS

Several limitations should be considered when interpreting these findings in this study. First, the study cohort was relatively small, particularly within the pAF subgroup (N = 3), which may have limited statistical power and increased the risk of type II error when comparing AF subtypes and only focussed on right atrial tissue samples. In addition, the persAF group comprised five patients and higher cell areas were concentrated in a subset of them (Figure 4), so the persAF–control difference may be sensitive to individual patients. The concentration of higher cell areas in a subset may also reflect heterogeneity within persistent AF, including atrial myopathy arising from different underlying conditions (Winters, Isaacs et al. 2023), which we could not test. The substantial inter-patient variability observed for cardiomyocyte area and cellular spacing measurements further emphasizes the need for larger cohorts to confirm these observations. Relative connective tissue content was quantified as total connective tissue on Masson’s trichrome sections, and endomysial fibrosis was not separately quantified; boundary-boundary distance is a manual proxy for intercellular spacing that has not been validated against fluorescence-based measures of endomysial fibrosis. Because manual tracing was restricted to transversely cut myocytes with clearly defined borders, the number of measurements per slice was small relative to automated approaches on fluorescence-labelled sections, and measurements are subject to selection: boundary-boundary distance could be assessed only where cell borders were distinguishable, which is not always the case with Masson’s trichrome. Staining that labels myocyte borders and the intervening matrix consistently, such as WGA, would avoid this restriction. The depth of sampled regions relative to the epicardial surface was not measured. Because increased endomysial fibrosis has been reported only in the outer 0.5–1 mm of the epicardium (Verheule, Tuyls et al. 2013), a layer-restricted change of this kind could be missed by whole-slide RelCT and by measurements made in selected regions.

Clinical factors such as heart failure, which were associated with atrial histology in previous work, could not be adjusted for in a cohort of this size, and a same-section comparison with established methods was beyond the scope of this study. In addition, the cohort was restricted to men aged ≥64 years who were never or ex-smokers; this reduces confounding by sex, age, and smoking status but limits generalisability, including to women, and sex differences could not be assessed. Manual measurements were also made by a single trained technician; training used blinded data, and measurements from a blinded trainer were correlated with those of the technician in a small sample before the full dataset was segmented, but reliability was assessed in a small sample only and larger reliability studies are warranted.

Second, all tissue samples were obtained from patients undergoing cardiac surgery and therefore may not be representative of the wider AF population or patients with lone AF. Structural remodelling may also be influenced by underlying cardiovascular comorbidities, including valvular heart disease and heart failure, making it difficult to separate AF-specific changes from those associated with the underlying surgical pathology (Ajmone Marsan, Delgado et al. 2023, Kawczynski, Gilbers et al. 2025, Autherith, Hauptmann et al. 2026). Similar limitations have been acknowledged in previous human histological studies of AF (Maesen, Verheule et al. 2022). Third, although we quantified relative connective tissue content and several measures of cardiomyocyte morphology, we did not directly assess the microstructural organisation of the extracellular matrix. This is particularly relevant in light of the findings of Maesen et al., (Maesen, Verheule et al. 2022) who demonstrated that endomysial fibrosis, rather than total fibrosis burden, was most strongly associated with AF complexity. While our boundary-boundary distance measurements provide an estimate of intercellular spacing, they may not fully capture the three-dimensional organisation of endomysial connective tissue or its potential impact on electrical coupling between adjacent cardiomyocytes.

Finally, this study was limited to structural analysis using histological staining and did not include functional electrophysiological measurements. Consequently, we cannot determine whether the observed increases in cardiomyocyte size and nucleus-to-nucleus distance contribute directly to conduction abnormalities, AF maintenance, arrhythmia burden/density, or arrhythmogenic substrate formation, nor the impact of drug therapies. Future studies that focus on integrating high-resolution tissue imaging with electrophysiological mapping and computational modelling will be important for establishing the mechanistic relationship between microscopic structural remodelling and AF substrate complexity.

## ACKNOWLEDGEMENTS

RABB acknowledges research funds from the Ellis T Davies Fellowship Endowment, University of Liverpool. RABB and SJLRJ acknowledge funds from the LIV-SRF Voucher Scheme, University of Liverpool. We thank the technical staff at the LIV-SRF Histology Facility (University of Liverpool) for histology support.

## AUTHOR CONTRIBUTIONS

RABB, GL lead and directed the study. BK was the surgeon who collected the study samples. ZNA and RABB conducted histology data analysis and image segmentation, NT and SJLRJ were involved in sample collection, and GC processed the samples for histology. NT performed RelCT statistics. SV, RABB, ZNA contributed to early stages of image analysis development. ABO wrote the matlab script for Relative connective tissue analysis. GM and SL performed image analysis and statistical analysis.

US, RABB and SV were involved in data interpretation. RABB and ZNA wrote the first draft of the paper and all co-authors contributed to the writing of the manuscript.

## SUPPLEMENTAL Figures

**Supplementary Figure 1:**
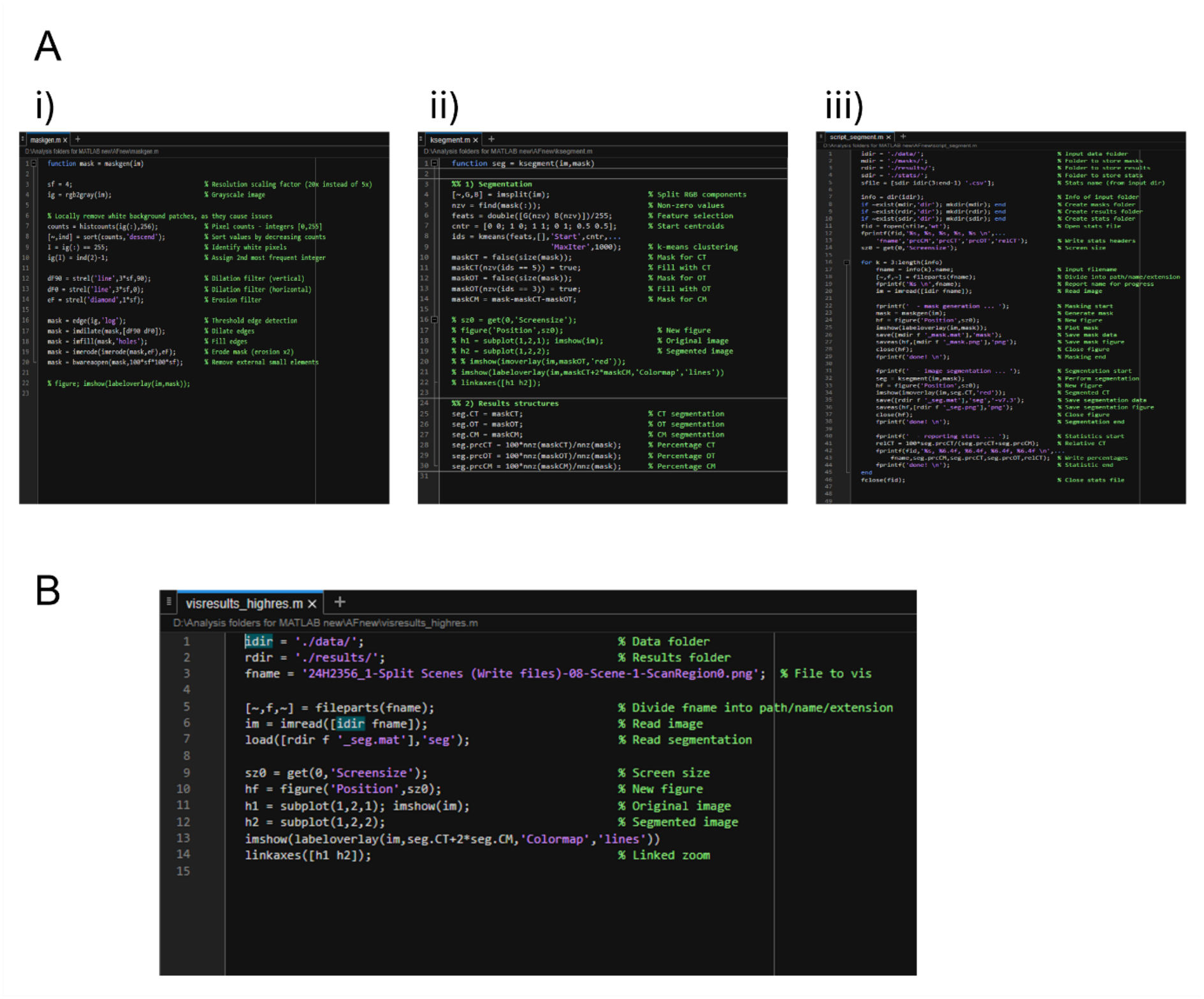
Custom MATLAB scripts for automated connective tissue segmentation and visualisation. **(A)** Core segmentation functions: (i) *maskgen.m*, generating a tissue mask via binary dilation, hole filling, and related morphological operations; (ii) *ksegment.m*, applying k-means clustering to the red, green, and blue channels of the masked image to identify tissue clusters; (iii) *script_segment.m*, classifying clusters into connective tissue, cardiomyocytes, and other cardiac tissue and quantifying tissue composition across all images in a directory. **(B)** *visresults_highres.m*, used to generate high-resolution overlay visualisations of segmentation results.

